# Divergent paths in audiovisual speech integration in humans and audiovisual speech recognition models

**DOI:** 10.64898/2026.12.27.777016

**Authors:** Zhengye Wang, Gantang Li, Suiping Wang, Chenjie Dong

## Abstract

In recent years, audiovisual speech recognition (AVSR) models have been proposed as computational tools for investigating human audiovisual speech integration. However, whether these models employ audiovisual speech processes similar to those of humans remains unclear. Based on the Bayesian inference framework and using established findings in human audiovisual speech perception (e.g., McGurk illusion) as benchmarks, we systematically compared human behavioral responses, from a large-scale dataset (100 speakers and 342,426 trials), with those of three representative AVSR models: AV-HuBERT, Whisper-Flamingo, and USR 2.0. Our results revealed differences across all five dimensions of comparison. First, AVSR models generally exhibited lower unisensory syllable recognition accuracy than humans. Second, the benefits of audiovisual congruency varied across models. Third, AVSR models differed from humans in both the types and magnitude of McGurk illusion responses, exhibiting fewer illusory fusion responses or predominantly producing other nonveridical responses. Fourth, the associations between unisensory recognition precision and McGurk susceptibility were weaker or less consistently observed in AVSR models than in humans. Finally, none of the tested models reproduced human speaker-specific response patterns across all three measures of auditory recognition accuracy, visual recognition accuracy, and McGurk illusion rate. Together, these findings suggest that similar illusory responses do not necessarily imply similar audiovisual integration processes and that current AVSR models should be used with caution as computational models of human audiovisual speech integration. More broadly, this study provides a systematic framework for evaluating multimodal AI models as computational models of human multisensory perception.

## Introduction

For much of human history, humans have been the only known agents capable of segregating and integrating auditory speech and visual articulatory signals to achieve more accurate and coherent speech during face-to-face communication [1, 2]. However, recent advances in audiovisual speech recognition (AVSR) models appear to have changed this situation, with these models exhibiting superior speech recognition performance with audiovisual signals compared with unisensory (primarily auditory) speech recognition models [3, 4]. These similarities in perceptual outcomes between humans and AVSR models not only attracted the attention of researchers from psychology [5], neuroscience [6], and artificial intelligence (AI) [7], but also raised an important question: do AVSR models employ similar audiovisual integration processes to achieve perceptual outcomes similar to those of humans [8–10]?

Several recent studies investigated this question by comparing the responses of AVSR models and human perceivers in the McGurk effect task [8–11], a classic paradigm for studying audiovisual integration [12, 13]. In this task, human perceivers typically integrate an auditory signal (e.g., the spoken syllable /ba/) with a visual signal (e.g., the facial articulation of /ga/) and report an illusory percept (e.g., /da/) that differs from both unisensory inputs [13, 14]. The rationale behind these studies is that if the outputs of an AVSR model in the McGurk effect task match the illusory responses of human participants, the model may employ audiovisual speech integration strategies similar to those of humans and could thus serve as a computational model of human audiovisual speech integration [8, 9].

Paralleling the illusory /da/ responses in human perceivers, several AVSR models generate illusory /da/ outputs when presented with McGurk illusion stimuli (e.g., auditory /ba/ paired with visual /ga/) [7–9, 15, 16]. Both early neural networks, including feedforward neural networks and multimodal deep autoencoders, trained on small sets of speech stimuli [7, 15], and recent transformer-based deep neural networks trained on large-scale natural speech datasets [8, 9, 11] exhibited human-like illusions. Furthermore, the models’ illusory responses were unlikely to reflect random recognition errors, as illusory /da/ responses occurred more frequently for McGurk stimuli (e.g., auditory /ba/ paired with visual /ga/) than for control stimuli (e.g., auditory /ba/ paired with visual /ba/ or their unisensory components) [7, 9, 11]. These findings suggest that AVSR models appear to experience McGurk-like illusions similar to those of humans and may provide computational tools for simulating and investigating human audiovisual speech integration mechanisms [7–9].

Despite similarities in overall illusory responses, AVSR models and humans appear to differ in several aspects of audiovisual speech integration [5, 9, 10]. First, AVSR models generally exhibit lower recognition accuracy for the unisensory counterparts of McGurk stimuli (e.g., auditory /ba/ and visual /ga/) than human participants, particularly in the visual modality (e.g., recognition accuracy in AV-HuBERT) [9, 17]. In humans, variability in McGurk susceptibility is closely associated with unisensory recognition precision [18–21], whereas it remains unclear whether similar associations exist in AVSR models. Second, AVSR models appear to differ from humans in both the types and magnitude of McGurk responses. For instance, AVSR models generally produce fewer illusory fusion responses (e.g., /da/) than humans [8] and a higher proportion of other nonveridical responses, such as “ah” and “uh” [9]. Third, human perceivers are sensitive to variations in acoustic and visual articulatory features across speakers, resulting in substantial interspeaker variability in the McGurk effect [17, 18, 21, 22]. It remains unclear whether AVSR models capture such interspeaker variability in human McGurk susceptibility.

These findings suggest that similar overall responses to McGurk stimuli may reflect only a superficial resemblance between humans and AVSR models, providing an initial but insufficient basis for inferring similarities in their underlying audiovisual integration processes [23]. Several characteristics of human audiovisual speech integration either appear to differ between humans and AVSR models or remain unexplored in these models. A useful computational model of human audiovisual speech perception should not only reproduce the overall magnitude of the McGurk effect but also capture the relationships between unisensory and audiovisual perception and the variability in perceptual responses to speech signals across speakers [22]. It therefore remains unclear whether AVSR models employ human-like audiovisual integration processes and can serve as valid computational models of human audiovisual speech perception.

To address this question, we designed a systematic framework for comparing humans and AVSR models across five dimensions, grounded in Bayesian inference and benchmarked against established findings in human audiovisual speech perception. These dimensions include unisensory speech recognition precision, benefits from audiovisual congruency, audiovisual illusion susceptibilities, associations between unisensory and audiovisual speech perception, and interspeaker variability in speech perception. Specifically, we used the largest published McGurk effect dataset from human participants to date (comprising 100 speakers and 342,426 trials in total) [18, 21] and compared unisensory and audiovisual responses between human perceivers and three representative AVSR models: AV-HuBERT [24], Whisper-Flamingo [4], and USR 2.0 [3] (Fig. 1a). We first compared difference in unisensory precision and the benefits of audiovisual congruency between human participants and AVSR models (Fig. 1b, Dim. 1–2), two fundamental characteristics of human audiovisual speech perception [25–28]. Then, we compared responses to McGurk stimuli recorded from 100 speakers (Fig. 1b, Dim. 3) and examined the associations between variations in unisensory percepts and McGurk illusion susceptibility (Fig. 1b, Dim. 4), which have been consistently observed in human perceivers [18, 19, 29]. Finally, we examined whether AVSR models capture the substantial interspeaker variability in unisensory and audiovisual speech perception observed in humans [17, 20, 21, 30] (Fig. 1b, Dim. 5).

**Fig. 1.**
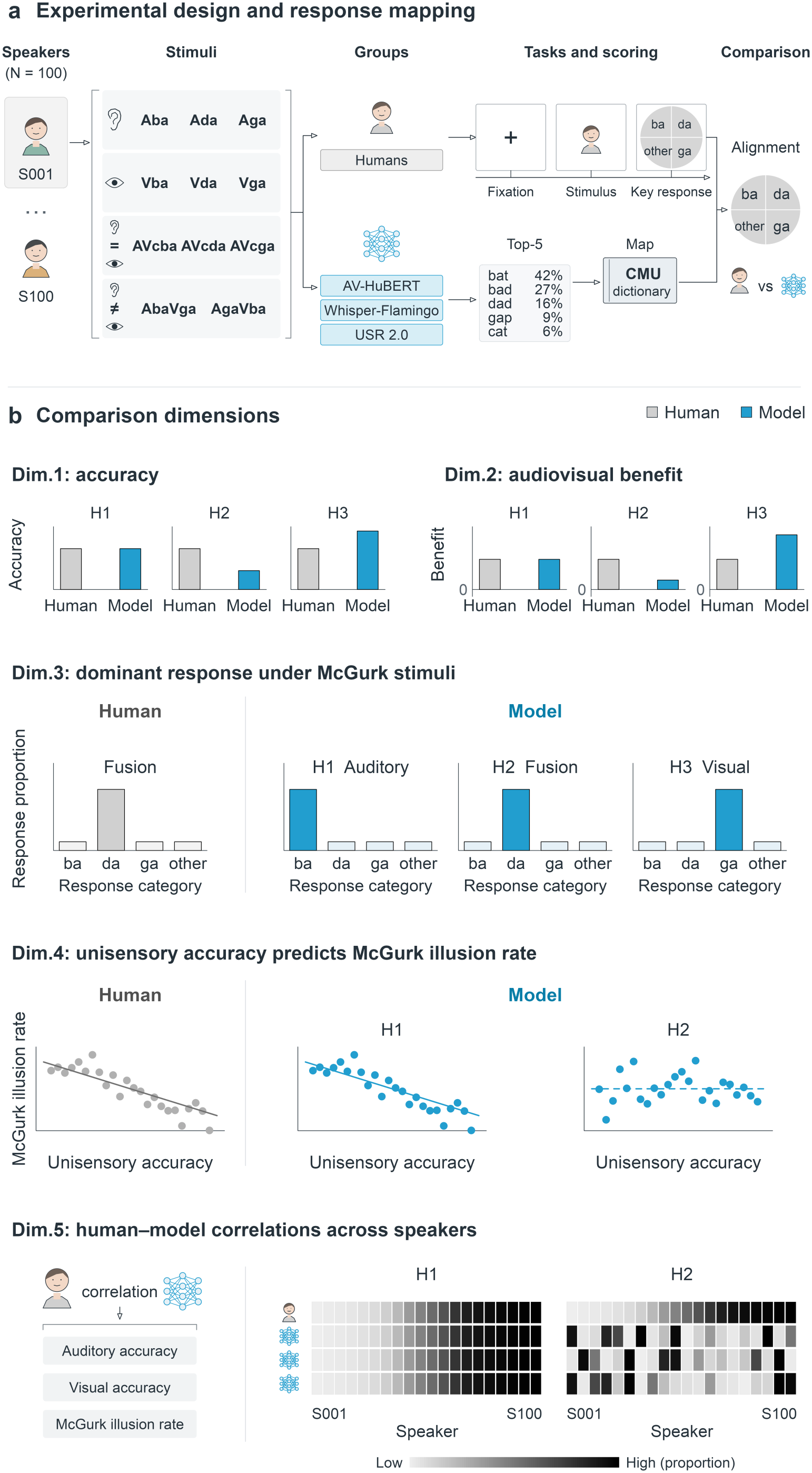
Experimental design and hypotheses. (a) Experimental design. Syllables from 100 speakers are presented in auditory, visual, audiovisual congruent, and audiovisual incongruent conditions. Humans complete a four-alternative forced-choice task. Models generate five candidate predictions, the initial phonemes of which are mapped via the CMU Pronouncing Dictionary onto the same four response categories: “ba,” “da,” “ga,” and “other.” (b) Dimensions of human–model comparison. Accuracy: syllable categorization accuracy is compared between humans and models. Audiovisual benefit: gains in accuracy from auditory to congruent audiovisual syllables are compared between humans and models. Dominant response under McGurk stimuli (A_ba_V_ga_): response proportions are compared among “ba,” “da,” “ga,” and “other” categories within each participant type. Unisensory accuracy and McGurk illusion rate (da%): in humans, higher unisensory accuracy predicts lower McGurk illusion rates across speakers. Cross-speaker correlations between human and model: correlations are calculated separately for auditory accuracy, visual accuracy, and McGurk illusion rate. A = auditory; V = visual; AVc = congruent audiovisual; CMU = Carnegie Mellon University; Dim = dimension.

Overall, we observed differences across all five dimensions of comparison. First, AVSR models generally exhibited lower unisensory accuracy than human perceivers in both auditory and visual modalities. Second, the benefits of audiovisual congruency varied across AVSR models. AV-HuBERT showed benefits comparable to those observed in humans, whereas congruent visual speech provided greater benefits for USR 2.0 and smaller benefits for Whisper-Flamingo than for human perceivers. Third, AVSR models differed from humans in both the types and magnitude of illusory responses for the McGurk stimuli. Specifically, humans predominantly produced illusory fusion responses, USR 2.0 exhibited a lower fusion rate, AV-HuBERT predominantly produced other nonveridical responses, and Whisper-Flamingo produced auditory responses. Fourth, the associations between unisensory recognition precision and McGurk susceptibility were weaker or less consistently observed in AVSR models than in humans. Finally, none of the tested models showed significant correlations with human responses across speakers on auditory accuracy, visual accuracy, and McGurk illusion rate. These findings suggest that current AVSR models appear to employ audiovisual integration processes different from those of humans and should be used with caution as computational models of human audiovisual speech integration.

## Methods

### Stimuli

Stimuli were speech clips of one hundred speakers (47 men, 53 women, aged 18–30 years) from previously published datasets [18, 21]. For each speaker, eleven stimuli were included, which were auditory (A_ba_, A_da_, and A_ga_), visual (V_ba_, V_da_, and V_ga_), and audiovisual congruent (AVc_ba_, AVc_da_, and AVc_ga_) stimuli. Additionally, two audiovisual incongruent stimuli were included: the McGurk illusion stimulus (auditory /ba/ dubbed onto visual /ga/, A_ba_V_ga_), and the audiovisual incongruent stimulus (auditory /ga/ dubbed onto visual /ba/, A_ga_V_ba_). While the A_ba_V_ga_ stimulus typically elicits a fused “da” percept, the A_ga_V_ba_ stimulus typically does not fuse into a “da” response but can elicit combination percepts (e.g., “gaba” on “A_ga_V_ba_”) or simply be perceived as the auditory component (i.e., “ga” on “A_ga_V_ba_”) [12, 14].

### Participants

#### Human participants

Human behavioral data were obtained from two previous studies: thirty participants (17 women; mean age = 20.43 years, SD = 2.72) from Wang et al. [21] and thirty-seven participants (17 women; age range = 18–25 years) from experiment three of Dong et al. [18]. The two studies included stimuli from eighty and twenty speakers, respectively.

#### AVSR models

Based on previous studies, three models were selected for comparison with human perceivers. The AV-HuBERT model consists of four functional parts: separate auditory and visual feature extractors; a shared 24-layer Transformer encoder that combines auditory and visual features; and a sequence-to-sequence decoder that generates text tokens [24]. The Whisper-Flamingo model consists of four functional parts: a Whisper auditory encoder; an AV-HuBERT visual encoder; gated cross-attention modules that incorporate visual features into the text decoder; and a Whisper decoder that generates text tokens [4]. The USR 2.0 model consists of five functional parts: separate auditory and visual feature extractors; a shared Transformer encoder that processes unimodal or combined audiovisual features; a connectionist temporal classification (CTC) output head; and an attention-based decoder that generates text tokens [3].

### Data acquisition

#### Syllable categorization of human participants

Participants completed auditory, visual, and audiovisual sessions of a syllable categorization task. Each trial began with a 500 ms fixation, followed by a 2,000 ms stimulus, and a syllable categorization with a four-alternative forced-choice response screen (unlimited duration). They selected “ba,” “da,” “ga,” or “other” to report the syllable they heard in auditory and audiovisual trials or saw in visual trials.

#### Syllable recognition of AVSR models

The models processed the same stimuli in a syllable-recognition task, with their outputs mapped to the same four categories. Speech stimuli were presented to all three models using the default processing pipeline described in the official implementations (AV-HuBERT: https://github.com/facebookresearch/av_hubert; Whisper-Flamingo: https://github.com/roudimit/whisper-flamingo; USR 2.0: https://github.com/ahaliassos/usr2). For each stimulus, models generated the five highest-ranked response predictions and their decoding scores, yielding 5,500 candidates per model (100 speakers × 11 syllables × 5 candidates). The first phoneme of each response was classified as one of the phonemes in the Carnegie Mellon pronouncing dictionary (CMU; http://www.speech.cs.cmu.edu/cgi-bin/cmudict) as described in Yu et al. [31] and mapped to the four response categories: “B” to “ba”; “D, DH, T, and TH” to “da”; “G” to “ga”; and all remaining phonemes to “other”.

### Data analysis

#### Data exclusion

For human responses, we used the preprocessed data described in the source studies [18, 21]. The dataset included 93,486 auditory trials, 93,621 visual trials, 93,314 congruent audiovisual trials, 30,917 McGurk trials (A_ba_V_ga_), and 31,088 audiovisual incongruent trials (A_ga_V_ba_), across 100 speakers and 67 perceivers.

For AI model responses, predictions with no response (i.e., empty transcriptions) or no English lexical token were excluded from the 5,500 candidates generated by each model. The resulting exclusion rates were 0% for AV-HuBERT, 0.16% for Whisper-Flamingo and 5.64% for USR 2.0. At least one usable prediction was retained in each speaker stimulus from each model.

#### Behavioral measures

We calculated the proportions of the four response choices (“ba,” “da,” “ga,” and “other”) to each stimulus of each speaker in each human participant and AVSR model. We quantified the performance of humans and models using three behavioral measures. (1) McGurk illusion rate, defined as the proportion of “da” responses to A_ba_V_ga_ stimuli. (2) Response accuracy, defined as the proportion of responses matching the target syllable in auditory, visual, and audiovisual congruent conditions (e.g., the proportion of “ba” responses to A_ba_). (3) Audiovisual benefit, defined as the difference in accuracy between audiovisual congruent stimuli and their auditory counterparts (e.g., the “ba” response proportion for AVc_ba_ minus that for A_ba_).

### Statistical comparison

#### Comparing responses to unisensory and audiovisual congruent stimuli between humans and AVSR models

To compare the response accuracy of humans and AVSR models, we conducted linear mixed-effects (LME) model analysis in R (version 4.5.0) with the nlme and emmeans packages. Separate models were fitted for auditory, visual, and audiovisual congruent stimuli, yielding three models. In each model, the dependent variable was accuracy. The fixed factor was participant type (humans, AV-HuBERT, Whisper-Flamingo, and USR 2.0), syllable (/ba/, /da/, and /ga/) and their interaction, and the random variable was speaker. The full model was specified as:

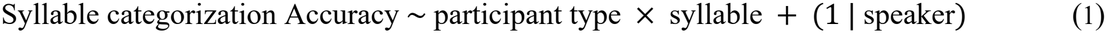

To compare differences in audiovisual benefits between humans and AVSR models on syllable categorization, we performed an LME model with audiovisual benefit as the dependent variable. The fixed factor was participant type, syllable, and their interaction, and the random variable was speaker. The full model was specified as:

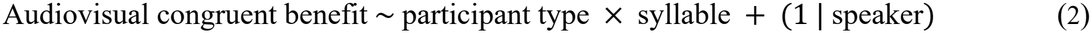

Models were fitted using restricted maximum likelihood (REML), with residual variances estimated separately for each participant type. Multiple-comparisons correction for 27 tests (humans versus each of three models for each of three syllables in each of the auditory, visual, and congruent audiovisual conditions) was applied using the Bonferroni method with an α level set at 0.05.

#### Comparing responses to McGurk stimuli between humans and AVSR models

We, first, assessed the effects of adding incongruent visual speech on auditory syllable categorization in humans and AVSR models [9] with paired *t* tests on the proportion of each response category (“ba,” “da,” “ga,” and “other”) between A_ba_ and A_ba_V_ga_. Multiple-comparisons correction for 16 tests (based on four response categories and four participant types) was applied using the Bonferroni method with an α level set at 0.05.

Then, we tested which response on McGurk stimuli predominated in humans and AVSR models using an LME model with the proportion of each response option as the dependent variable, participant type (human, AV-HuBERT, Whisper-Flamingo, and USR 2.0) and response options (“ba”, “da”, “ga”, and “other”) and their interaction as independent variables, and speakers as the random variable. The full model was specified as:

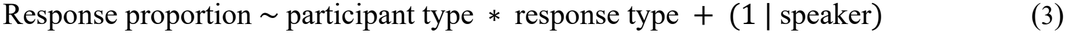

Multiple-comparisons correction for 24 tests (based on 6 comparisons among the four response categories for each of the four participant types) was applied using the Bonferroni method with an α level set at 0.05.

Third, to examine whether the models reproduce the human relationship between unisensory precision and the McGurk effect, a stable relationship in human perceivers and speakers [18, 21, 25], we evaluated whether unisensory precision predicted variation in “da” response rates across speakers, using a separate linear regression model for each participant type. The dependent variable was the McGurk illusion rate. Auditory and visual categorization accuracy were entered jointly as predictors. For Whisper-Flamingo, only auditory accuracy was included because visual accuracy was zero across speakers. Multiple-comparisons correction for 8 tests (based on auditory and visual accuracy for each of the four participant types) was applied using the Bonferroni method with an α level set at 0.05.

#### Comparing responses to audiovisual incongruent stimuli between humans and AVSR models

To further assess the modality preferences in humans and AVSR models, we conducted the same analyses on the audiovisual incongruent stimulus (A_ga_V_ba_) as on the McGurk stimuli. Within each participant type, we performed paired *t* tests between A_ga_ and A_ga_V_ba_ to assess changes in the proportion of each response category (“ba,” “da,” “ga,” and “other”). For the A_ga_V_ba_ condition, we fitted a separate LME model with response proportion as the dependent variable. The fixed factor was participant type, response type (ba, da, ga, other) and their interaction, and the random variable was speaker.

#### Examining response consistency across speakers between humans and AVSR models

To take advantage of the multi-speaker dataset, we examined whether human and model responses varied similarly across speakers. Specifically, we calculated Kendall’s *τ-b* between human and model response proportions for the same one hundred speakers. Correlations were calculated separately for auditory accuracy on A_ba_ stimuli, visual accuracy on V_ga_ stimuli and McGurk illusion rate on A_ba_V_ga_ stimuli.

## Results

### Differences in unisensory and audiovisual accuracy between humans and AVSR models

In general, AVSR models exhibited lower response accuracy than humans across all modalities (Supplementary materials, Tables S1 and S2). For visual stimuli (Fig. S1a), all models exhibited significantly lower accuracy than humans for all three syllables. For auditory and audiovisual congruent stimuli (Figs. S1b and S1c), all models exhibited significantly lower accuracy than humans for all three syllables, except for USR 2.0, which showed equivalent accuracy to human participants on auditory and audiovisual /ba/ stimuli.

The benefit of audiovisual congruent presentation also differed between models and humans. The LME model revealed significant main effects of participant type (*F*(3, 1089) = 24.08, *p* = 4.31 × 10⁻¹⁵) and syllable (*F*(2, 1089) = 8.23, *p* = 2.85 × 10⁻⁴), as well as a significant participant type × syllable interaction (*F*(6, 1089) = 7.47, *p* = 7.34 × 10⁻⁸). Post hoc comparisons showed that, for syllable /ba/, Whisper-Flamingo exhibited a significantly smaller benefit than humans (Whisper-Flamingo = 1.64% ± 17.90%, humans = 11.23% ± 11.77%; *t*(1089) = −5.32, *p*_Bonferroni_ = 2.67 × 10^−6^; Fig. S2a; Tables S3 and S4). This smaller benefit was accompanied by low visual categorization accuracy in Whisper-Flamingo (11.16% ± 18.89%; Fig. S1a; Table S1). For syllable /da/, USR 2.0 exhibited a significantly larger benefit than humans (USR 2.0 = 25.60% ± 50.33%, humans = 6.41% ± 7.15%; *t*(1089) = 4.55, *p*_Bonferroni_ = 1.24 × 10⁻⁴; Fig. S2b; Tables S3 and S4). This larger benefit was accompanied by moderate unisensory categorization accuracies in USR 2.0 (auditory: 51.67% ± 43.83%; visual: 48.08% ± 37.70%; Figs. S1a–S1b). By comparison, humans showed higher auditory accuracy (86.77% ± 15.57%; Fig. S1b; Table S1), leaving less room for improvement. For syllable /ga/, Whisper-Flamingo exhibited a significantly smaller benefit than humans (Whisper-Flamingo = −5.82% ± 16.17%, humans = 2.54% ± 1.83%; *t*(1089) = −4.63, *p*_Bonferroni_ = 8.67 × 10⁻⁵), whereas USR 2.0 exhibited a significantly larger benefit (USR 2.0 = 25.78% ± 43.98%, humans = 2.54% ± 1.83%; *t*(1089) = 5.52, *p*_Bonferroni_ = 9.12 × 10⁻⁷; Fig. S2c). AV-HuBERT did not differ significantly from humans for any of the three syllables (Table S4).

To summarize, AV-HuBERT showed benefits consistent with those observed in humans, whereas congruent visual speech provided greater benefits in USR 2.0 and smaller benefits in Whisper-Flamingo for specific syllables.

### Differences in McGurk illusion susceptibility between humans and AVSR models

On the McGurk stimuli (A_ba_V_ga_), the incongruent visual syllable (V_ga_) altered the responses of both humans and AVSR models, but in different ways. When comparing A_ba_ to A_ba_V_ga_, humans (Fig. 2a) and USR 2.0 (Fig. 2d) exhibited a decrease in “ba” responses accompanied by an increase in “da” responses. By contrast, AV-HuBERT (Fig. 2b) shifted primarily toward “other” and “ga” responses, whereas Whisper-Flamingo’s (Fig. 2c) responses remained concentrated on “ba” (Table S5).

**Fig. 2.**
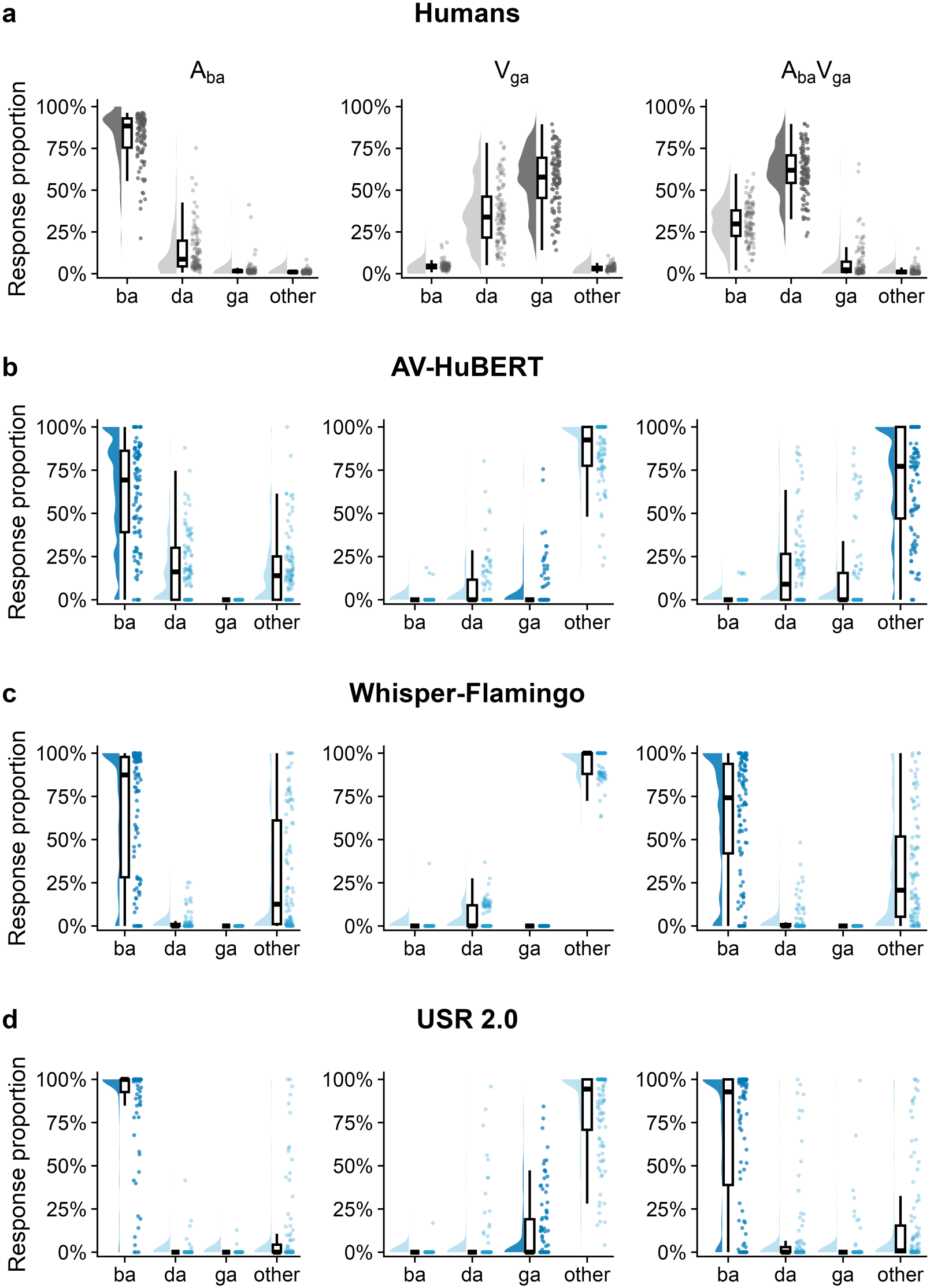
Response distributions for auditory, visual, and McGurk stimuli. (a) Humans. (b) AV-HuBERT. (c) Whisper-Flamingo. (d) USR 2.0. Columns show A_ba_, V_ga_, and A_ba_V_ga_, respectively. Points represent 100 speakers. Gray denotes humans, and blue denotes models. Darker color and higher opacity highlight the target category in unimodal conditions and the dominant category in A_ba_V_ga_. Dominance is defined as a significantly higher response proportion than each of the other categories in LME comparisons. In A_ba_V_ga_, “ba” is the auditory response, “ga” is the visual response, and “da” is the fusion response.

The predominant responses to McGurk stimuli were also different between humans and AVSR models. The LME model revealed a significant main effect of response type (F(3, 1485) = 172.96, *p* = 3.67 × 10⁻⁹⁶) and a significant participant type × response type interaction (F(9, 1485) = 234.30, *p* = 1.57 × 10⁻²⁷⁷; Table S6). Post hoc comparisons showed that humans exhibited fusion-dominant responses, with significantly higher proportions of “da” responses than those for the other three response options (all *p*_Bonferroni_ < .001; Fig. 2a; Tables S7 and S8). By contrast, Whisper-Flamingo and USR 2.0 exhibited auditory-dominant responses, with significantly higher proportions of “ba” responses than those for the other three response options (all *p*_Bonferroni_ < .001; Figs. 2c and 2d; Tables S7 and S8). AV-HuBERT predominantly produced “other” responses (all *p*_Bonferroni_ < .001; Fig. 2b; Tables S7 and S8).

### Unisensory percepts predicted McGurk illusion susceptibility in humans but not consistently in AVSR models

AVSR models did not consistently exhibit associations between unisensory precision and McGurk illusion rates observed in humans. For A_ba_ stimuli, in humans, higher auditory categorization accuracy predicted lower McGurk illusion rates (*b* = −0.29, *t*(97) = −3.28, *p*_Bonferroni_ = .012), indicating that a 1% increase in the probability of “ba” responses on A_ba_ trials was associated with approximately a 0.29% decrease in the probability of perceiving the illusion on McGurk trials. Whisper-Flamingo showed a similar negative prediction (*b* = −0.09, *t*(98) = −3.92, *p*_Bonferroni_ = .001), indicating that a 1% increase in the probability of “ba” responses on A_ba_ trials was associated with approximately a 0.085% decrease in the probability of fusion response on McGurk trials. Neither AV-HuBERT nor USR 2.0 showed a significant auditory association (Fig. 3; Table S9).

**Fig. 3.**
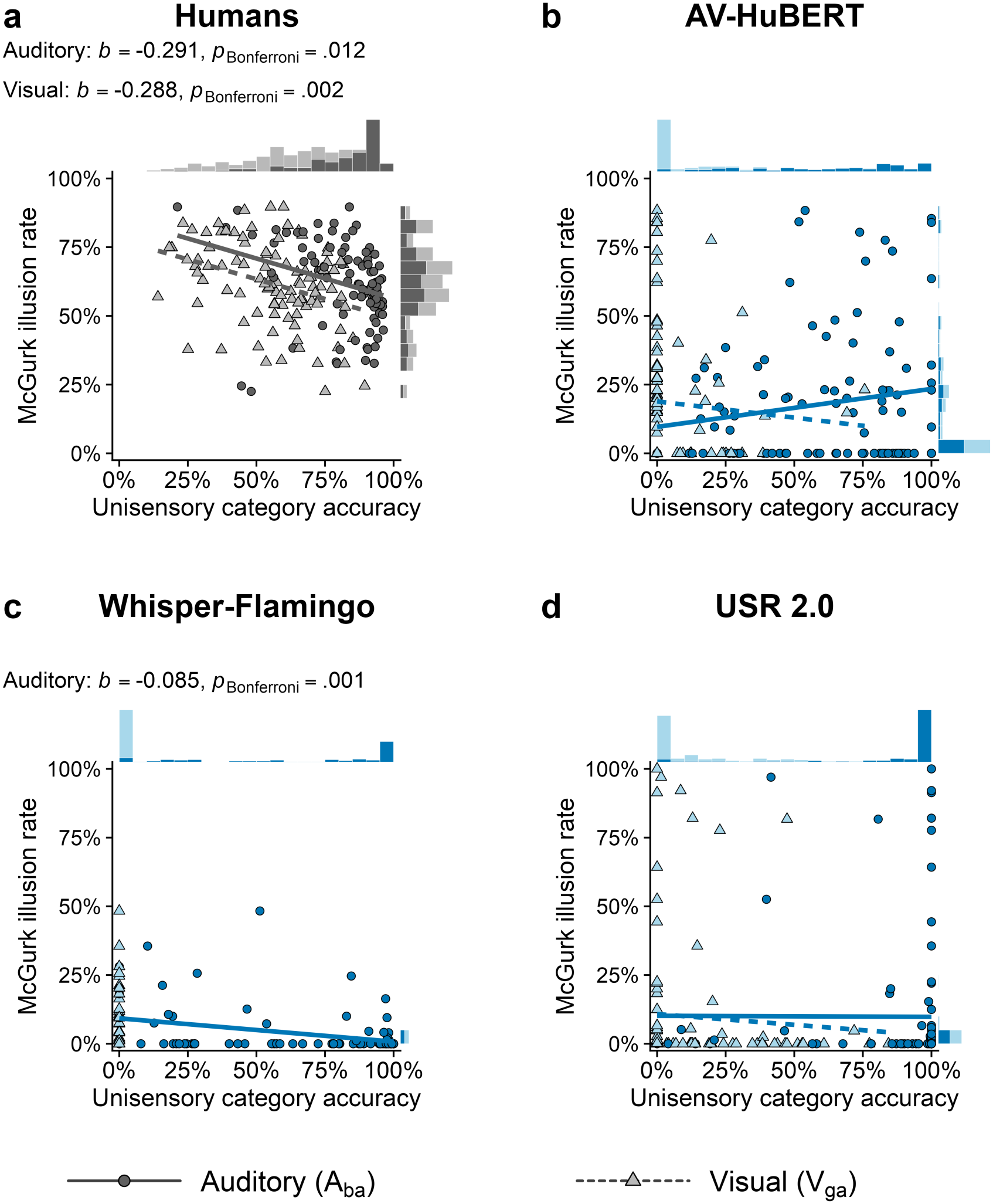
Unisensory predictors of McGurk illusion rates across speakers. (a) Humans. (b) AV-HuBERT. (c) Whisper-Flamingo. (d) USR 2.0. Points represent 100 speakers. Lines show predictions from the joint regressions with the other predictor held at its mean. The line for Whisper-Flamingo shows the auditory-only fit because its visual accuracy was zero across all speakers.

For V_ga_ stimuli, in humans, higher visual categorization accuracy predicted lower McGurk illusion rates (*b* = −0.29, *t*(97) = −3.81, *p*_Bonferroni_ = .002), indicating that a 1% increase in the probability of “ga” responses on V_ga_ trials was associated with approximately a 0.29% decrease in the probability of perceiving the illusion on McGurk trials. Neither AV-HuBERT nor USR 2.0 showed a significant visual association. The visual association could not be estimated for Whisper-Flamingo because its visual accuracy was zero across all speakers (Fig. 3; Table S9).

### Different responses to audiovisual incongruent stimuli between humans and AVSR models

On the audiovisual incongruent stimuli (A_ga_V_ba_), human responses were concentrated on the auditory /ga/ syllable, whereas model responses were more influenced by the incongruent visual syllable /ba/. Paired *t* tests showed that, when comparing A_ga_ to A_ga_V_ba_, in humans, “ga” response proportions increased slightly but significantly (% of reporting auditory syllable: 95.79% to 96.75%), whereas “ba” response proportions (% of reporting visual syllable: 1.07% to 1.66%) did not change significantly. By contrast, in USR 2.0, “ga” response proportions did not change significantly (% of reporting auditory syllable: 51.64% to 63.97%), whereas “ba” response proportions increased significantly (% of reporting visual syllable: 0.00% to 17.54%). Similarly, AV-HuBERT and Whisper-Flamingo both showed significant decreases in “ga” response proportions (% of reporting auditory syllable: AV-HuBERT: 29.52% to 9.28%; Whisper-Flamingo: 53.99% to 35.90%), accompanied by significant increases in “ba” response proportions (% of reporting visual syllable: AV-HuBERT: 2.10% to 39.77%; Whisper-Flamingo: 2.00% to 7.61%; Fig. S3; Table S10).

For responses to A_ga_V_ba_ stimuli, humans and USR 2.0 predominantly produced “ga” responses (auditory syllable). By contrast, Whisper-Flamingo predominantly produced “other” responses. In AV-HuBERT, “ba” and “other” response proportions were each significantly higher than those of “da” and “ga,” but did not differ significantly from each other (Fig. S3; Tables S11 and S12). These trends were consistent with the modality preferences observed with McGurk stimuli.

### Inconsistent response patterns between humans and AVSR models across speakers

Audiovisual speech recognition models did not consistently reproduce human audiovisual speech perception in responses to individual stimuli. For auditory categorization accuracy (Fig. 4a; Table S13), AV-HuBERT showed a significant positive correlation with humans across speakers (Kendall’s *τ-b*= .202, *p*_Bonferroni_ = .047). For visual categorization accuracy (Fig. 4b), neither AV-HuBERT nor USR 2.0 showed a significant correlation with humans across speakers. The correlation could not be estimated for Whisper-Flamingo because its visual accuracy was zero across all speakers (Table S13). For McGurk illusion rate (Fig. 4c; Table S13), USR 2.0 showed a significant positive correlation with humans (Kendall’s τ-*b* = .297, *p*_Bonferroni_ = 1.40 × 10⁻³). The remaining human–model correlations were not significant.

**Fig. 4.**
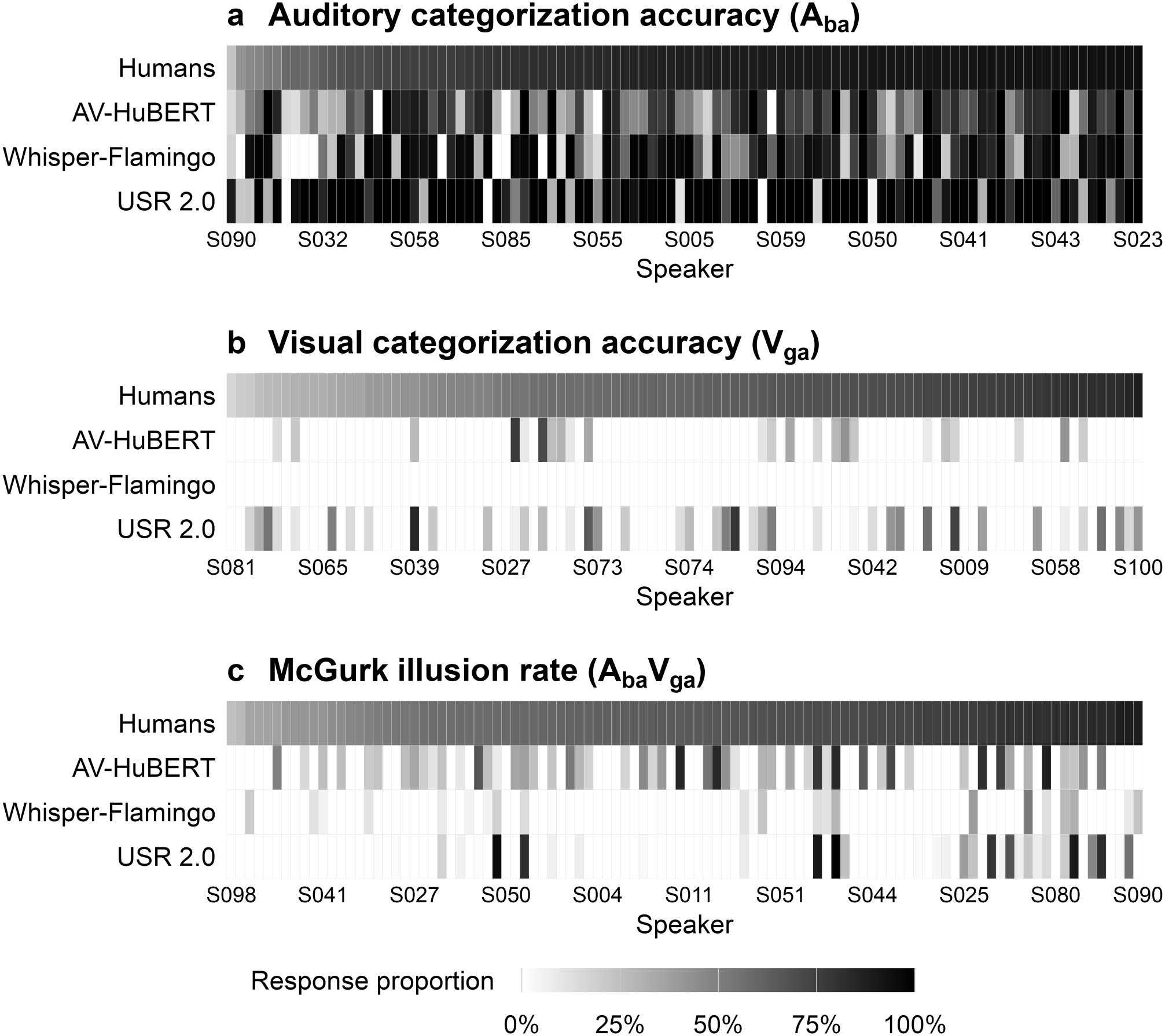
Response proportions across speakers. (a) Auditory categorization accuracy for A_ba_. (b) Visual categorization accuracy for V_ga_. (c) McGurk illusion rates for A_ba_V_ga_. Columns represent 100 speakers; rows represent humans and the three models. Within each panel, speakers are ordered from left to right by increasing human response proportion, with the same order applied to all participant types. Darker cells indicate higher response proportions. Speaker ordering is determined separately for each condition.

## Discussion

Using established findings from human audiovisual speech perception as benchmarks, we found that humans and AVSR models appear to follow divergent paths in processing auditory and visual speech signals. Our results revealed differences across all five dimensions of comparison. First, AVSR models generally exhibited lower unisensory recognition accuracy than human perceivers in both auditory and visual modalities. Second, the benefits of audiovisual congruency varied across AVSR models. AV-HuBERT showed benefits comparable to those observed in humans, whereas congruent visual speech provided greater benefits for USR 2.0 and smaller benefits for Whisper-Flamingo than for human perceivers. Third, when presented with McGurk stimuli (AbaVga), AVSR models differed from humans in both the types and magnitude of illusory responses. Specifically, humans predominantly produced illusory fusion responses (“da”, 61.53%), USR 2.0 exhibited a lower fusion rate (“da”, 9.84%), AV-HuBERT predominantly produced other nonveridical response (“others”, 67.79%), and Whisper-Flamingo exhibited no significant McGurk effect (“da”, 3.47%). Fourth, the associations between unisensory recognition precision and McGurk susceptibility were weaker in AVSR models than in humans. Finally, none of the tested models showed significant correlations with human responses across speakers on all three measures (auditory recognition accuracy, visual recognition accuracy, and McGurk illusion rate). Overall, although some of the tested AVSR models reproduced the McGurk effect, as previously reported [8, 9, 11], they appear to employ audiovisual integration processes different from those of humans. These findings suggest that current AVSR models should be used with caution as computational models of human audiovisual speech integration.

Consistent with recent studies, current AVSR models exhibit a hallmark of human audiovisual integration (e.g., AV-HuBERT) [8, 9], but differ from humans in the variants and magnitude of the McGurk effect. We found that adding incongruent V_ga_ stimuli biased the recognition of A_ba_ stimuli in humans and in two of the tested models (USR 2.0 and AV-HuBERT), but the direction of this audiovisual bias varied across humans and models. For instance, humans tended to report the fusion percept “da” whereas AV-HuBERT reported more “no-initial-consonant” responses [9]. USR 2.0 exhibited the same variant of the McGurk effect as humans, showing a significant increase in the proportion of “da” responses (A_ba_: 0.92%; A_ba_V_ga_: 9.84%), but produced a lower proportion of illusion response than humans (humans: 61.53% vs. 9.84%). By contrast, Whisper-Flamingo showed no significant McGurk effect, maintaining recognition of the auditory syllable. More importantly, all models showed divergent predominant responses from those of humans, suggesting that they have response preferences that differ markedly from those of humans. Furthermore, only USR 2.0 showed significant correlations with human McGurk illusion rates across speakers, whereas such correlations among human perceivers have been reported in several previous studies [18, 21]. From a Bayesian inference perspective [1, 23, 32], these differences between AVSR models and human perceivers may arise from differences in several key aspects of audiovisual processing, including unisensory reliability (precision), relative weighting of auditory and visual signals (modality dominance), and prior knowledge.

As in human audiovisual speech perception, unisensory recognition performance may provide insights into the different response preferences for McGurk stimuli between humans and AVSR models [18, 25]. First, AVSR models differed from humans in the recognition of the unisensory counterparts of McGurk stimuli. For auditory /ba/, both humans and models predominantly reported the correct syllable (humans: 82.13%; models: 62.18%–87.90%). However, for visual /ga/, the recognition accuracy of the models was considerably lower than that of humans (humans: 56.32%; models: 0%–12.29%), with models predominantly reporting “other” responses (Fig. 2). This suggests that differences in McGurk responses between humans and models may partly arise from differences in visual speech representations. Specifically, AVSR models may not have developed an internal representational space for speech syllables comparable to that of humans [32]. According to the CIMS (causal inference of multisensory speech) Bayesian model proposed by Magnotti and Beauchamp [32], /da/ is articulated without lip closure, sharing visual features with /ga/, while its acoustic features resemble those of /ba/. Thus, the fusion percept represents a perceptual compromise between conflicting sensory cues [13]. Such representational relationships provide a perceptual basis for generating fusion responses [9, 33]. In contrast, atypical visual speech representations in AVSR models may disrupt these relationships, leading to fewer /da/ fusion responses and a greater tendency toward alternative perceptual outcomes.

Similarly, the weaker associations between unisensory recognition precision and the magnitude of the McGurk effect in AVSR models further suggest that these models may employ audiovisual processing mechanisms different from those of humans. Humans integrate audiovisual speech depending on sensory reliability and on whether the cues are inferred to share a common cause [1, 32, 34–36]. For a given audiovisual incongruent input, two mechanisms operate. First, greater sensory precision can make the incongruence easier to detect and thus favor segregation, whereas lower precision can increase tolerance of the incongruence [18]. Second, noisier encoding makes the encoded percept more likely to cross a category boundary, leading to incorrect category responses [32, 37]. Consistently, higher auditory /ba/ and visual /ga/ accuracy were both associated with lower McGurk illusion rates across speakers in humans [18, 21]. In contrast, USR 2.0, which produced the same McGurk effect variant as humans (fusion “da”), still did not reproduce the human relationship between unisensory precision and McGurk illusion rates (Fig. 3). In addition, our results revealed that no single model correlated significantly with humans on all three measures, auditory accuracy, visual accuracy, and McGurk illusion rate across speakers (Fig. 4). These findings were consistent with a divergent path in audiovisual speech integration between humans and current AVSR models.

Beyond unisensory perception, we also found differences in modality preferences between humans and AVSR models, which may further contribute to their divergent responses to McGurk and audiovisual incongruent stimuli. Audiovisual speech perception involves the weighting of auditory and visual cues, with differences in their relative weights leading to different modality preferences [38]. Such modality preferences can be inferred from the similarity between the response distributions to audiovisual incongruent stimuli (i.e., A_ba_V_ga_ and A_ga_V_ba_) and those to their unisensory counterpart stimuli [14, 20]. In USR 2.0 and Whisper-Flamingo, the response distributions to audiovisual incongruent stimuli were aligned with those to the auditory counterpart syllables, suggesting an auditory preference, whereas in AV-HuBERT, the response distributions to audiovisual incongruent stimuli were more aligned with those to the visual counterpart syllables, suggesting a visual preference. Consequently, although the different models had similar recognition distributions for the unisensory counterpart syllables, they produced markedly inconsistent distributions under audiovisual incongruent stimuli. In contrast, human participants flexibly weight auditory and visual speech cues according to their relative reliability [38, 39].

Furthermore, prior knowledge and speaker normalization enable human perceivers to achieve relatively stable speech perception despite variations in acoustic and visual articulatory features across speakers [40–42]. Nevertheless, human perceivers remain sensitive to these variations, resulting in substantial interspeaker variability in the McGurk effect [17, 22]. In humans, although McGurk susceptibility varied substantially across both perceivers and speakers, speaker-specific patterns of McGurk susceptibility were relatively consistent across perceivers [18]. However, none of the tested AVSR models reproduced these patterns. These findings suggest that current AVSR models may differ from humans in how they represent and process speaker-specific audiovisual speech features, potentially reflecting differences in prior knowledge and speaker normalization processes.

### Limitations

The goal of this study was not to determine whether humans or AVSR models perform better or worse in audiovisual speech recognition, but rather to systematically evaluate the validity of AVSR models as computational tools for investigating human audiovisual speech perception, by comparing model responses with large-scale human behavioral data within an established theoretical framework of human audiovisual integration. Although our results provide consistent evidence of differences between humans and AVSR models, several limitations should be acknowledged. First, human responses were obtained via a four-alternative forced-choice task, whereas model outputs were mapped onto the same four categories based on the initial phonemes of their word-level transcriptions [9]. This difference in response acquisition may partly account for the divergent response distributions. Nevertheless, studies using alternative response measures, such as decoding internal model representations [8] or collecting open-choice human reports [9, 17], have similarly found lower McGurk illusion rates in models than in humans, suggesting that this divergence is not merely an artifact of response mapping. Second, the models were trained to transcribe continuous speech into words [3, 4, 24], whereas our stimuli consisted of isolated syllables; this mismatch between training and test inputs may have contributed to the models’ lower recognition accuracy [43], particularly in visual speech. However, humans also acquire speech primarily from naturalistic continuous input yet accurately recognize speech at both the word and syllable levels [44, 45], making this generalization gap itself noteworthy. Third, we did not directly manipulate sensory reliability in humans and models during the syllable categorization task, making it difficult to determine how they integrate or segregate audiovisual cues according to modality reliability. Further studies need to manipulate sensory reliability using psychophysical paradigms and incorporate multi-task designs [1, 10]. Finally, although our study revealed that AVSR models, like humans, exhibit substantial inter-speaker variability in the McGurk effect, they lack cross-speaker correspondence with humans, and the sources of this divergence remain to be identified. Despite these limitations, improving the performance and human-likeness of DNN models informed by human cognitive research is a promising direction [46, 47], and the present study provides a cognitive framework for understanding audiovisual speech integration in AVSR models.

## Conclusion

Based on the Bayesian inference framework and using established findings in human audiovisual speech perception as benchmarks, this study revealed divergent paths in the processing and integration of auditory and visual speech signals between humans and audiovisual speech recognition models. Specifically, AVSR models generally exhibited lower unisensory recognition accuracy than humans, and the benefits of audiovisual congruency varied across models. AVSR models also differed from humans in both the types and magnitude of responses to a classic audiovisual speech illusion, the McGurk effect. Humans predominantly produced illusory fusion responses, whereas USR 2.0 exhibited a lower fusion rate, AV-HuBERT predominantly produced other nonveridical responses, and Whisper-Flamingo produced auditory responses. The associations between unisensory recognition precision and McGurk susceptibility were weaker or less consistently observed in AVSR models than in humans. Furthermore, none of the tested models showed significant correlations with human responses across speakers on all three measures (auditory accuracy, visual accuracy, and McGurk illusion rate). These findings suggest that current AVSR models employ audiovisual integration processes different from those of humans and should be used with caution as computational models of human audiovisual speech integration. More broadly, this study also provides a systematic framework for evaluating the validity of multimodal AI models as computational tools for investigating human multisensory perception by comparing model responses with large-scale human behavioral data within an established theoretical framework.

## Data and code availability

The processed human behavioral data, AVSR model data, scripts, and additional supporting information will be made publicly available on Science Data Bank for non-commercial use upon publication.

## Declarations

### Conflicts of interest

All authors declare that they have no conflicts of interest.

### Ethics approval

This study was performed in line with the principles of the Declaration of Helsinki. The protocol for the study was approved by the Human Research Ethics Committee of the School of Psychology at South China Normal University.

### Consent to participate

All participants gave informed consent to participate in this study.

### Consent for publication

All participants gave consent for publication of their data in a journal article.

#### Authors’ contributions

Zhengye Wang, conceptualization, stimulus collection, data collection, data analysis, writing manuscript, revising manuscript. Gantang Li, revising manuscript. Suiping Wang, revising manuscript, supervision, resources and funding acquisition. Chenjie Dong, conceptualization, writing manuscript, revising manuscript, supervision, and funding acquisition.

### Funding

This research was funded by the National Natural Science Foundation of China (No. 32500931; No. 32171051); the Computational Neuroscience Foundation for Young Scholars, South China Normal University (SCNUEDF2025051D); the Key Research and Development Program of Guangdong, China (2023B0303010004); and grant from the Research Center for Brain Cognition and Human Development, Guangdong, China (No. 2024B0303390003).

## Acknowledgments

The authors would like to thank all the speakers and perceivers participating in this study.

## Notes

### Competing Interest Statement

The authors have declared no competing interest.

