## Supplementary Materials for "Divergent paths in audiovisual speech integration in humans and audiovisual speech recognition models"

### Supplementary Figures

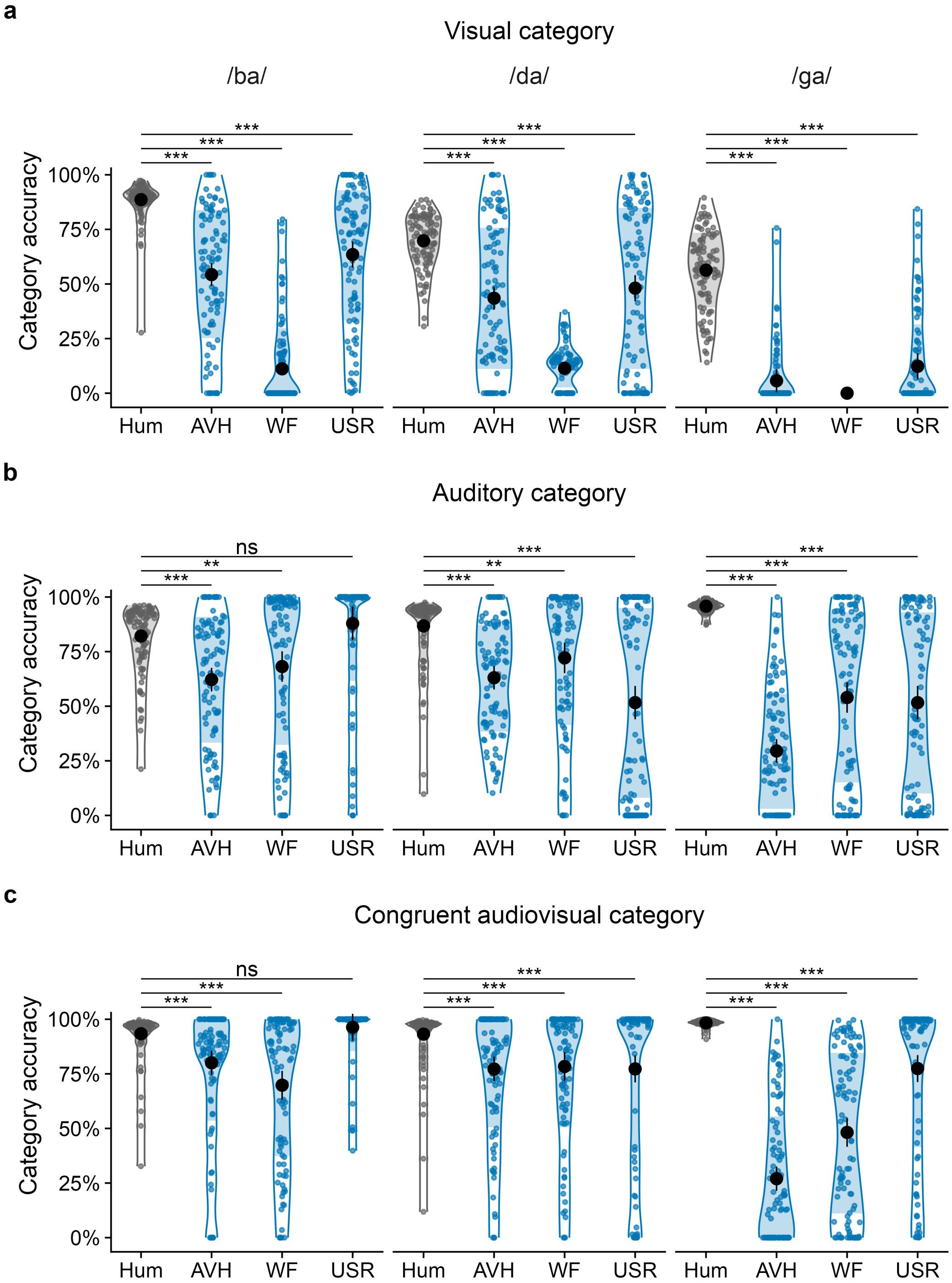


**Fig. S1** Syllable categorization across modalities. (a) Visual categorization accuracy. (b) Auditory categorization accuracy. (c) Congruent audiovisual categorization accuracy. Hum = humans; AVH = AV-HuBERT; WF = Whisper-Flamingo; USR = USR 2.0. * $p < .05$, ** $p < .01$, *** $p < .001$, after Bonferroni correction; ns = not significant.

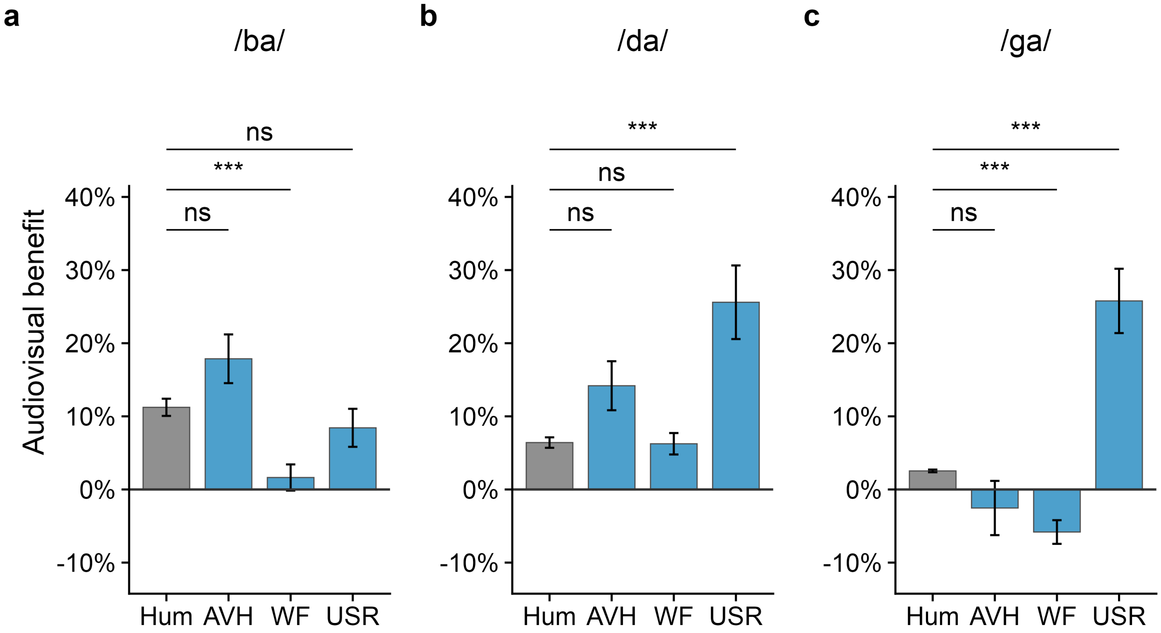


**Fig. S2** Audiovisual benefits for syllable categorization. (a) /ba/. (b) /da/. (c) /ga/. Benefit is congruent audiovisual accuracy minus auditory accuracy. Bars show means across 100 speakers; error bars show standard errors.

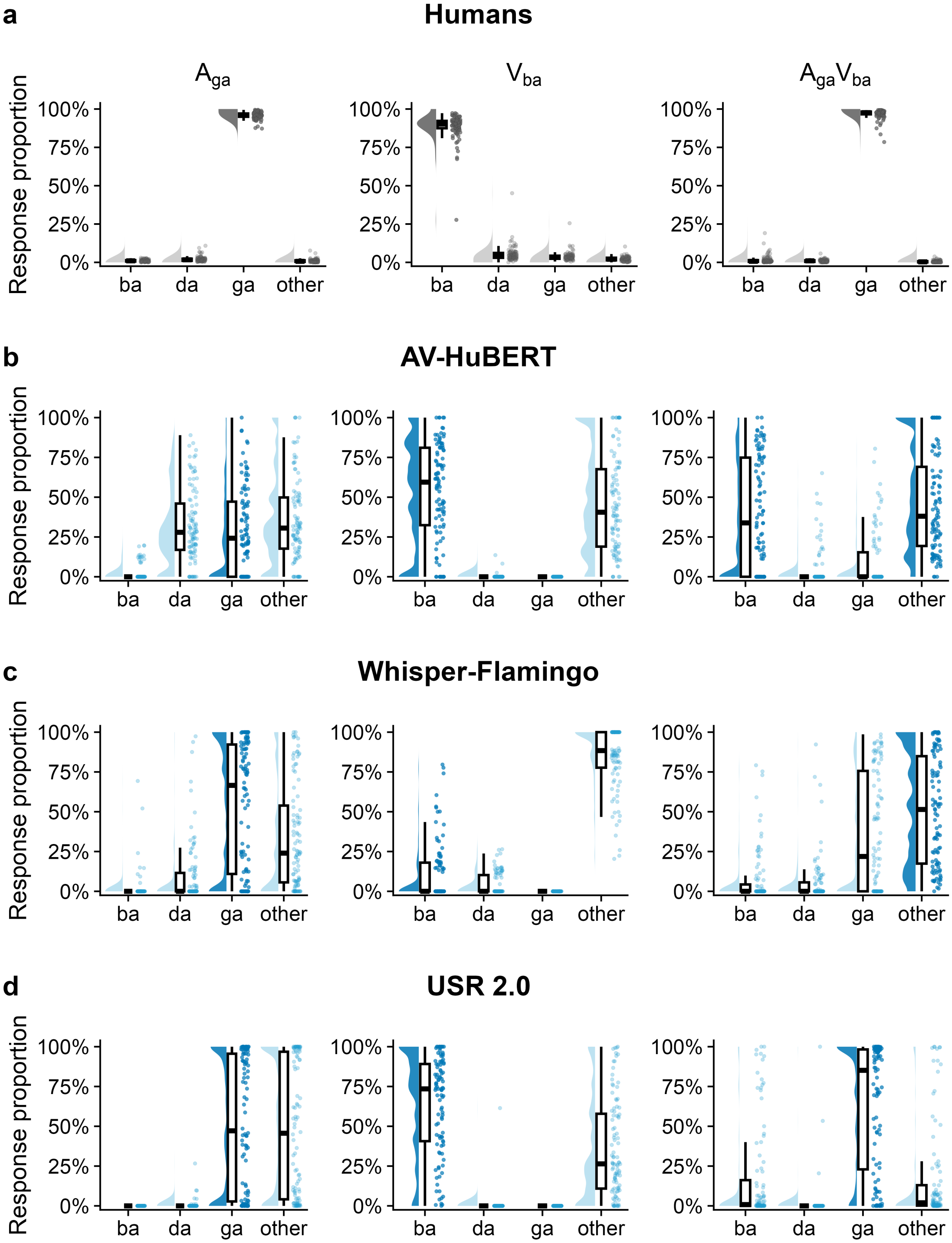



**Fig. S3** Response distributions for auditory, visual, and audiovisual incongruent stimuli. (a) Humans. (b) AV-HuBERT. (c) Whisper-Flamingo. (d) USR 2.0. In $A_{ga}V_{ba}$, “ga” is the auditory response and “ba” is the visual response.

### Supplementary Tables

**Table S1**

*Syllable categorization accuracy by modality, syllable, and participant type*

| Modality | Syllable | Hum | AVH | WF | USR |
| --- | --- | --- | --- | --- | --- |
| Visual | /ba/ | 88.63 ± 8.21 | 54.29 ± 29.77 | 11.16 ± 18.89 | 63.47 ± 30.45 |
| Visual | /da/ | 69.79 ± 12.06 | 43.47 ± 32.59 | 11.39 ± 9.06 | 48.08 ± 37.70 |
| Visual | /ga/ | 56.32 ± 17.51 | 5.69 ± 13.35 | 0.00 ± 0.00 | 12.29 ± 19.88 |
| Auditory | /ba/ | 82.13 ± 14.94 | 62.18 ± 29.37 | 68.16 ± 36.12 | 87.90 ± 26.66 |
| Auditory | /da/ | 86.77 ± 15.57 | 63.04 ± 25.06 | 72.13 ± 31.48 | 51.67 ± 43.83 |
| Auditory | /ga/ | 95.79 ± 2.20 | 29.52 ± 26.98 | 53.99 ± 39.41 | 51.64 ± 41.76 |
| Congruent AV | /ba/ | 93.36 ± 9.86 | 80.05 ± 26.89 | 69.80 ± 32.83 | 96.33 ± 11.37 |
| Congruent AV | /da/ | 93.18 ± 12.63 | 77.23 ± 27.63 | 78.38 ± 28.49 | 77.27 ± 38.25 |
| Congruent AV | /ga/ | 98.33 ± 1.28 | 26.98 ± 29.54 | 48.17 ± 37.22 | 77.42 ± 36.22 |

*Note.* $N = 100$ speakers per participant type. *SD* describes variation across speakers.

**Table S2**

*Model–human contrasts in syllable categorization accuracy*

| Modality | Syllable | Model | Δ (%) | 95% CI (%) | $t$ | $p_{\text{Bonferroni}}$ |
|---|---|---|---|---|---|---|
| V | /ba/ | AVH | −34.34 | [−43.44, −25.23] | −11.77 | $9.39 \times 10^{-29}$ |
| V | /ba/ | WF | −77.47 | [−82.92, −72.01] | −44.30 | $1.75 \times 10^{-244}$ |
| V | /ba/ | USR | −25.15 | [−35.32, −14.99] | −7.72 | $6.94 \times 10^{-13}$ |
| V | /da/ | AVH | −26.32 | [−35.42, −17.21] | −9.02 | $2.24 \times 10^{-17}$ |
| V | /da/ | WF | −58.40 | [−63.86, −52.94] | −33.40 | $1.62 \times 10^{-167}$ |
| V | /da/ | USR | −21.71 | [−31.87, −11.55] | −6.67 | $1.13 \times 10^{-9}$ |
| V | /ga/ | AVH | −50.63 | [−59.74, −41.53] | −17.35 | $2.59 \times 10^{-58}$ |
| V | /ga/ | WF | −56.32 | [−61.78, −50.86] | −32.21 | $5.42 \times 10^{-159}$ |
| V | /ga/ | USR | −44.03 | [−54.19, −33.86] | −13.52 | $3.57 \times 10^{-37}$ |
| A | /ba/ | AVH | −19.95 | [−29.06, −10.84] | −6.83 | $3.75 \times 10^{-10}$ |
| A | /ba/ | WF | −13.96 | [−25.44, −2.49] | −3.80 | $4.18 \times 10^{-3}$ |
| A | /ba/ | USR | 5.78 | [−6.71, 18.26] | 1.44 | 1.000 |
| A | /da/ | AVH | −23.73 | [−32.84, −14.62] | −8.13 | $3.20 \times 10^{-14}$ |
| A | /da/ | WF | −14.64 | [−26.11, −3.16] | −3.98 | $1.99 \times 10^{-3}$ |
| A | /da/ | USR | −35.10 | [−47.59, −22.61] | −8.77 | $1.79 \times 10^{-16}$ |
| A | /ga/ | AVH | −66.27 | [−75.38, −57.16] | −22.70 | $2.75 \times 10^{-92}$ |
| A | /ga/ | WF | −41.80 | [−53.28, −30.32] | −11.36 | $6.24 \times 10^{-27}$ |
| A | /ga/ | USR | −44.16 | [−56.64, −31.67] | −11.04 | $1.75 \times 10^{-25}$ |
| AVc | /ba/ | AVH | −13.31 | [−22.53, −4.09] | −4.51 | $1.98 \times 10^{-4}$ |
| AVc | /ba/ | WF | −23.56 | [−34.27, −12.85] | −6.87 | $2.99 \times 10^{-10}$ |
| AVc | /ba/ | USR | 2.97 | [−7.16, 13.10] | 0.92 | 1.000 |
| AVc | /da/ | AVH | −15.95 | [−25.17, −6.74] | −5.40 | $2.19 \times 10^{-6}$ |
| AVc | /da/ | WF | −14.80 | [−25.51, −4.09] | −4.31 | $4.77 \times 10^{-4}$ |
| AVc | /da/ | USR | −15.92 | [−26.05, −5.78] | −4.90 | $2.95 \times 10^{-5}$ |
| AVc | /ga/ | AVH | −71.35 | [−80.56, −62.13] | −24.15 | $3.92 \times 10^{-102}$ |
| AVc | /ga/ | WF | −50.16 | [−60.87, −39.45] | −14.61 | $7.18 \times 10^{-43}$ |
| AVc | /ga/ | USR | −20.91 | [−31.04, −10.78] | −6.44 | $4.82 \times 10^{-9}$ |

*Note.* Δ and $t$ are oriented as model minus human; df = 1089.

**Table S3**

*Audiovisual benefit by syllable and participant type*

| Syllable | Hum | AVH | WF | USR |
|---|---|---|---|---|
| /ba/ | 11.23 ± 11.77 | 17.87 ± 33.31 | 1.64 ± 17.90 | 8.43 ± 26.00 |
| /da/ | 6.41 ± 7.15 | 14.19 ± 33.51 | 6.25 ± 14.66 | 25.60 ± 50.33 |
| /ga/ | 2.54 ± 1.83 | −2.53 ± 37.08 | −5.82 ± 16.17 | 25.78 ± 43.98 |

**Table S4**

*Model–human contrasts in audiovisual benefit*

| Syllable | Model | $\Delta$ (%) | 95% CI (%) | $t$ | $p_{\text{Bonferroni}}$ |
|---|---|---|---|---|---|
| /ba/ | AVH | 6.64 | [−4.19, 17.46] | 1.87 | 1.000 |
| /ba/ | WF | −9.60 | [−15.09, −4.10] | −5.32 | $2.67 \times 10^{-6}$ |
| /ba/ | USR | −2.80 | [−15.64, 10.03] | −0.67 | 1.000 |
| /da/ | AVH | 7.77 | [−3.06, 18.60] | 2.19 | .610 |
| /da/ | WF | −0.16 | [−5.66, 5.33] | −0.09 | 1.000 |
| /da/ | USR | 19.19 | [6.35, 32.02] | 4.55 | $1.24 \times 10^{-4}$ |
| /ga/ | AVH | −5.07 | [−15.90, 5.76] | −1.43 | 1.000 |
| /ga/ | WF | −8.35 | [−13.85, −2.86] | −4.63 | $8.67 \times 10^{-5}$ |
| /ga/ | USR | 23.25 | [10.41, 36.08] | 5.52 | $9.12 \times 10^{-7}$ |

**Table S5**

*Changes in response proportions from $A_{ba}$ to $A_{ba}V_{ga}$*

| Participant type | Response | Δ (%) | SEΔ (%) | 95% CI (%) | $t$ | $p_{\text{Bonferroni}}$ |
|---|---|---|---|---|---|---|
| Hum | ba | −51.82 | 1.08 | [−55.08, −48.57] | −48.18 | < .001 |
| Hum | da | 47.42 | 1.40 | [43.20, 51.65] | 34.00 | < .001 |
| Hum | ga | 4.04 | 0.73 | [1.84, 6.25] | 5.55 | < .001 |
| Hum | other | 0.36 | 0.17 | [−0.16, 0.88] | 2.08 | .643 |
| AVH | ba | −61.57 | 2.93 | [−70.46, −52.68] | −20.98 | < .001 |
| AVH | da | −1.12 | 3.35 | [−11.28, 9.04] | −0.33 | 1.000 |
| AVH | ga | 13.37 | 2.48 | [5.84, 20.90] | 5.38 | < .001 |
| AVH | other | 49.31 | 3.16 | [39.74, 58.89] | 15.60 | < .001 |
| WF | ba | −4.15 | 2.52 | [−11.79, 3.48] | −1.65 | 1.000 |
| WF | da | 1.32 | 0.66 | [−0.69, 3.33] | 1.99 | .783 |
| WF | ga | 0.00 | 0.00 | — | — | — |
| WF | other | 2.83 | 2.46 | [−4.62, 10.29] | 1.15 | 1.000 |
| USR | ba | −18.24 | 4.60 | [−32.17, −4.31] | −3.97 | .002 |
| USR | da | 8.92 | 2.51 | [1.31, 16.54] | 3.55 | .009 |
| USR | ga | 3.22 | 1.34 | [−0.84, 7.28] | 2.40 | .290 |
| USR | other | 6.10 | 3.88 | [−5.65, 17.84] | 1.57 | 1.000 |

**Table S6**

*Joint Wald F tests of audiovisual incongruent stimuli*

| Stimulus | Effect | $df_1$ | $df_2$ | $F$ | $p$ |
| --- | --- | --- | --- | --- | --- |
| $A_{ba}V_{ga}$ | Participant type | 3 | 1485 | 0.00 | 1.000 |
| $A_{ba}V_{ga}$ | Response type | 3 | 1485 | 172.96 | $3.67 \times 10^{-96}$ |
| $A_{ba}V_{ga}$ | Participant type × response type | 9 | 1485 | 234.30 | $1.57 \times 10^{-277}$ |
| $A_{ga}V_{ba}$ | Participant type | 3 | 1485 | 0.00 | 1.000 |
| $A_{ga}V_{ba}$ | Response type | 3 | 1485 | 289.72 | $4.92 \times 10^{-148}$ |
| $A_{ga}V_{ba}$ | Participant type × response type | 9 | 1485 | 295.70 | $< 1 \times 10^{-300}$ |

*Note.* The four response proportions sum to 1 for each speaker and participant type, so their equally weighted mean is 0.25 for every participant type. This constraint yields $F = 0$ for the participant type main effect in $A_{ba}V_{ga}$ and $A_{ga}V_{ba}$.

**Table S7**

*Response distributions and predominant responses for McGurk stimuli*

| Participant type | ba | da | ga | other | Predominant response |
|---|---|---|---|---|---|
| Hum | 30.30 ± 11.70 | 61.53 ± 14.71 | 6.64 ± 10.93 | 1.53 ± 2.09 | Fusion (da) |
| AVH | 0.62 ± 3.03 | 18.22 ± 24.32 | 13.37 ± 24.84 | 67.79 ± 30.11 | Other |
| WF | 64.01 ± 34.31 | 3.47 ± 8.33 | 0.00 ± 0.00 | 32.52 ± 31.26 | Auditory (ba) |
| USR | 69.66 ± 39.48 | 9.84 ± 24.31 | 3.39 ± 13.28 | 17.10 ± 30.04 | Auditory (ba) |

**Table S8**

*LME comparisons among McGurk response categories*

| Participant type | Comparison | Δ (%) | 95% CI (%) | $t$ | $p_{\text{Bonferroni}}$ |
|---|---|---|---|---|---|
| Hum | ba − da | −31.23 | [−35.99, −26.47] | −20.22 | < .001 |
| Hum | ba − ga | 23.67 | [18.91, 28.43] | 15.33 | < .001 |
| Hum | ba − other | 28.77 | [24.01, 33.54] | 18.64 | < .001 |
| Hum | da − ga | 54.90 | [50.13, 59.66] | 35.55 | < .001 |
| Hum | da − other | 60.00 | [55.24, 64.76] | 38.86 | < .001 |
| Hum | ga − other | 5.11 | [0.35, 9.87] | 3.31 | .023 |
| AVH | ba − da | −17.60 | [−27.66, −7.55] | −5.40 | < .001 |
| AVH | ba − ga | −12.75 | [−22.81, −2.70] | −3.91 | .002 |
| AVH | ba − other | −67.18 | [−77.23, −57.13] | −20.61 | < .001 |
| AVH | da − ga | 4.85 | [−5.20, 14.90] | 1.49 | 1.000 |
| AVH | da − other | −49.57 | [−59.62, −39.52] | −15.21 | < .001 |
| AVH | ga − other | −54.42 | [−64.47, −44.37] | −16.70 | < .001 |
| WF | ba − da | 60.54 | [50.25, 70.82] | 18.15 | < .001 |
| WF | ba − ga | 64.01 | [53.73, 74.29] | 19.19 | < .001 |
| WF | ba − other | 31.49 | [21.21, 41.77] | 9.44 | < .001 |
| WF | da − ga | 3.47 | [−6.81, 13.75] | 1.04 | 1.000 |
| WF | da − other | −29.05 | [−39.33, −18.77] | −8.71 | < .001 |
| WF | ga − other | −32.52 | [−42.80, −22.24] | −9.75 | < .001 |
| USR | ba − da | 59.82 | [47.43, 72.21] | 14.89 | < .001 |
| USR | ba − ga | 66.27 | [53.88, 78.66] | 16.50 | < .001 |
| USR | ba − other | 52.56 | [40.18, 64.95] | 13.08 | < .001 |
| USR | da − ga | 6.45 | [−5.94, 18.84] | 1.61 | 1.000 |
| USR | da − other | −7.26 | [−19.65, 5.13] | −1.81 | 1.000 |
| USR | ga − other | −13.71 | [−26.10, −1.32] | −3.41 | .016 |

**Table S9**

*Unisensory predictors of McGurk illusion rates across speakers*

| Stimulus | Participant type | $b$ | $SE$ | 95% CI | $t$ | $df$ | $p_{\text{Bonferroni}}$ |
|---|---|---|---|---|---|---|---|
| $A_{ba}$ | Hum | −0.2910 | 0.0887 | [−0.5388, −0.0431] | −3.28 | 97 | .012 |
| $A_{ba}$ | AVH | 0.1381 | 0.0830 | [−0.0940, 0.3702] | 1.66 | 97 | .795 |
| $A_{ba}$ | WF | −0.0849 | 0.0217 | [−0.1455, −0.0243] | −3.92 | 98 | .001 |
| $A_{ba}$ | USR | −0.0038 | 0.0926 | [−0.2625, 0.2549] | −0.04 | 97 | 1.000 |
| $V_{ga}$ | Hum | −0.2879 | 0.0757 | [−0.4994, −0.0764] | −3.81 | 97 | .002 |
| $V_{ga}$ | AVH | −0.1181 | 0.1826 | [−0.6286, 0.3925] | −0.65 | 97 | 1.000 |
| $V_{ga}$ | WF | — | — | — | — | — | — |
| $V_{ga}$ | USR | −0.0782 | 0.1241 | [−0.4251, 0.2687] | −0.63 | 97 | 1.000 |

*Note.* Hum = humans; AVH = AV-HuBERT; WF = Whisper-Flamingo; USR = USR 2.0. Regressions used auditory accuracy for $A_{ba}$ and visual accuracy for $V_{ga}$ to predict the proportion of “da” responses to $A_{ba}V_{ga}$ across 100 speakers. For WF, only auditory accuracy was included because visual /ga/ accuracy was zero across speakers. $b$ is the unstandardized regression coefficient, and $SE$ is its standard error. Confidence intervals and $p$ values use Bonferroni correction across 8 tests. “—” indicates the non-estimable WF visual coefficient.

**Table S10**

*Changes in response proportions from $A_{ga}$ to $A_{ga}V_{ba}$*

| Participant type | Response | $\Delta$ (%) | SE$\Delta$ (%) | 95% CI (%) | $t$ | $p_{\text{Bonferroni}}$ |
| --- | --- | --- | --- | --- | --- | --- |
| Hum | ba | 0.59 | 0.29 | [−0.29, 1.47] | 2.04 | .707 |
| Hum | da | −1.13 | 0.15 | [−1.60, −0.67] | −7.35 | < .001 |
| Hum | ga | 0.96 | 0.30 | [0.05, 1.86] | 3.21 | .028 |
| Hum | other | −0.42 | 0.08 | [−0.67, −0.17] | −5.03 | < .001 |
| AVH | ba | 37.67 | 3.55 | [26.91, 48.42] | 10.61 | < .001 |
| AVH | da | −27.58 | 2.54 | [−35.27, −19.89] | −10.87 | < .001 |
| AVH | ga | −20.24 | 3.10 | [−29.63, −10.85] | −6.53 | < .001 |
| AVH | other | 10.15 | 3.67 | [−0.98, 21.28] | 2.76 | .110 |
| WF | ba | 5.61 | 1.50 | [1.06, 10.15] | 3.73 | .005 |
| WF | da | −3.84 | 1.43 | [−8.16, 0.49] | −2.69 | .135 |
| WF | ga | −18.09 | 2.45 | [−25.51, −10.67] | −7.38 | < .001 |
| WF | other | 16.32 | 2.63 | [8.36, 24.28] | 6.21 | < .001 |
| USR | ba | 17.54 | 3.08 | [8.20, 26.89] | 5.69 | < .001 |
| USR | da | 1.16 | 1.06 | [−2.05, 4.36] | 1.09 | 1.000 |
| USR | ga | 12.33 | 4.87 | [−2.42, 27.08] | 2.53 | .206 |
| USR | other | −31.03 | 3.99 | [−43.13, −18.93] | −7.77 | < .001 |

**Table S11**

*Response distributions and predominant responses for audiovisual incongruent stimuli* ($A_{ga}V_{ba}$)

| Participant type | ba | da | ga | other | Predominant response |
|---|---|---|---|---|---|
| Hum | 1.66 ± 2.62 | 0.99 ± 0.85 | 96.75 ± 3.04 | 0.60 ± 0.65 | Auditory (ga) |
| AVH | 39.77 ± 34.58 | 5.01 ± 12.51 | 9.28 ± 17.93 | 45.95 ± 31.38 | “ba” and “other” |
| WF | 7.61 ± 16.83 | 5.97 ± 15.11 | 35.90 ± 36.71 | 50.52 ± 33.50 | Other |
| USR | 17.54 ± 30.84 | 1.74 ± 11.44 | 63.97 ± 39.26 | 16.75 ± 30.14 | Auditory (ga) |

**Table S12**

*LME comparisons among response categories for audiovisual incongruent stimuli ($A_{ga}V_{ba}$)*

| Participant type | Comparison | Δ (%) | 95% CI (%) | $t$ | $p_{\text{Bonferroni}}$ |
|---|---|---|---|---|---|
| Hum | ba − da | 0.67 | [−0.23, 1.58] | 2.29 | .530 |
| Hum | ba − ga | −95.09 | [−95.99, −94.18] | −323.88 | < .001 |
| Hum | ba − other | 1.07 | [0.16, 1.97] | 3.63 | .007 |
| Hum | da − ga | −95.76 | [−96.66, −94.85] | −326.17 | < .001 |
| Hum | da − other | 0.39 | [−0.51, 1.30] | 1.34 | 1.000 |
| Hum | ga − other | 96.15 | [95.25, 97.06] | 327.51 | < .001 |
| AVH | ba − da | 34.76 | [23.52, 46.00] | 9.54 | < .001 |
| AVH | ba − ga | 30.49 | [19.25, 41.73] | 8.36 | < .001 |
| AVH | ba − other | −6.18 | [−17.42, 5.07] | −1.69 | 1.000 |
| AVH | da − ga | −4.27 | [−15.51, 6.97] | −1.17 | 1.000 |
| AVH | da − other | −40.94 | [−52.18, −29.70] | −11.23 | < .001 |
| AVH | ga − other | −36.67 | [−47.91, −25.42] | −10.06 | < .001 |
| WF | ba − da | 1.63 | [−10.27, 13.54] | 0.42 | 1.000 |
| WF | ba − ga | −28.29 | [−40.19, −16.38] | −7.33 | < .001 |
| WF | ba − other | −42.91 | [−54.82, −31.01] | −11.11 | < .001 |
| WF | da − ga | −29.92 | [−41.83, −18.02] | −7.75 | < .001 |
| WF | da − other | −44.55 | [−56.45, −32.64] | −11.54 | < .001 |
| WF | ga − other | −14.62 | [−26.53, −2.72] | −3.79 | .004 |
| USR | ba − da | 15.81 | [2.85, 28.76] | 3.76 | .004 |
| USR | ba − ga | −46.42 | [−59.38, −33.46] | −11.05 | < .001 |
| USR | ba − other | 0.79 | [−12.17, 13.75] | 0.19 | 1.000 |
| USR | da − ga | −62.23 | [−75.19, −49.27] | −14.81 | < .001 |
| USR | da − other | −15.01 | [−27.97, −2.06] | −3.57 | .009 |
| USR | ga − other | 47.21 | [34.26, 60.17] | 11.23 | < .001 |

**Table S13**

*Response consistency across speakers*

| Measure | Pair | $N$ | $\tau\text{-}b$ | $z$ | $p_{\text{Bonferroni}}$ |
|---|---|---|---|---|---|
| Auditory accuracy | Hum–AVH | 100 | .202 | 2.95 | .047 |
| Auditory accuracy | Hum–WF | 100 | .119 | 1.75 | 1.000 |
| Auditory accuracy | Hum–USR | 100 | −.007 | −0.09 | 1.000 |
| Auditory accuracy | AVH–WF | 100 | .337 | 4.91 | $1.40 \times 10^{-5}$ |
| Auditory accuracy | AVH–USR | 100 | .101 | 1.34 | 1.000 |
| Auditory accuracy | WF–USR | 100 | .057 | 0.75 | 1.000 |
| Visual /ga/ accuracy | Hum–AVH | 100 | .048 | 0.62 | 1.000 |
| Visual /ga/ accuracy | Hum–WF | 100 | — | — | — |
| Visual /ga/ accuracy | Hum–USR | 100 | .047 | 0.63 | 1.000 |
| McGurk illusion rate | Hum–AVH | 100 | .061 | 0.84 | 1.000 |
| McGurk illusion rate | Hum–WF | 100 | .077 | 1.00 | 1.000 |
| McGurk illusion rate | Hum–USR | 100 | .297 | 3.91 | $1.40 \times 10^{-3}$ |
| McGurk illusion rate | AVH–WF | 100 | .139 | 1.67 | 1.000 |
| McGurk illusion rate | AVH–USR | 100 | .126 | 1.54 | 1.000 |
| McGurk illusion rate | WF–USR | 100 | .313 | 3.60 | $4.80 \times 10^{-3}$ |

*Note.* Hum = humans; AVH = AV-HuBERT; WF = Whisper-Flamingo; USR = USR 2.0. Each correlation used paired observations from the same 100 speakers. Two-sided Kendall’s $\tau\text{-}b$ tests use Bonferroni correction across 15 planned comparisons. “—” indicates the non-estimable human–WF visual correlation because WF visual /ga/ accuracy was zero across speakers.

### Supplementary Results

#### Syllable categorization accuracy

We first examined differences between models and humans in syllable categorization accuracy under auditory, visual, and congruent audiovisual conditions. For visual categorization (Fig. S1a), the LME model revealed significant main effects of participant type ($F(3, 1089) = 1345.12$, $p < 2.23 \times 10^{-308}$) and syllable ($F(2, 1089) = 284.40$, $p = 4.23 \times 10^{-100}$), as well as a significant participant type × syllable interaction ($F(6, 1089) = 32.30$, $p = 6.53 \times 10^{-36}$). Post hoc comparisons showed that all models exhibited significantly lower visual categorization accuracy than humans for all three syllables (all $p_{\text{Bonferroni}} < .001$; Tables S1 and S2).

For auditory categorization (Fig. S1b), the LME model revealed significant main effects of participant type ($F(3, 1089) = 199.03$, $p = 6.60 \times 10^{-103}$) and syllable ($F(2, 1089) = 34.76$, $p = 2.32 \times 10^{-15}$), as well as a significant participant type × syllable interaction ($F(6, 1089) = 40.90$, $p = 4.52 \times 10^{-45}$). Post hoc comparisons showed that all models exhibited significantly lower auditory categorization accuracy than humans for all three syllables (all $p_{\text{Bonferroni}} \leq .0042$), except for USR 2.0 in /ba/ categorization, which did not differ significantly from humans ($p_{\text{Bonferroni}} = 1.000$; Tables S1 and S2).

For congruent audiovisual categorization (Fig. S1c), the LME model revealed significant main effects of participant type ($F(3, 1089) = 191.32$, $p = 1.20 \times 10^{-99}$) and syllable ($F(2, 1089) = 77.81$, $p = 2.60 \times 10^{-32}$), as well as a significant participant type × syllable interaction ($F(6, 1089) = 51.23$, $p = 1.17 \times 10^{-55}$). Post hoc comparisons showed that all models exhibited significantly lower congruent audiovisual categorization accuracy than humans for all three syllables (all $p_{\text{Bonferroni}} < .001$), except for USR 2.0 in /ba/ categorization, which did not differ significantly from humans ($p_{\text{Bonferroni}} = 1.000$; Tables S1 and S2). These results suggest that the models are generally less accurate than humans in syllable categorization across modalities.
